# IMPC Metabolic Data Explorer: An Interactive Resource for Investigating Genetic Determinants of Metabolic Phenotypes in Mice

**DOI:** 10.64898/2026.12.01.770441

**Authors:** Holger Maier, Nathalia R. V. Dragano, Martin Hrabě de Angelis, Elida Schneltzer

## Abstract

The International Mouse Phenotyping Consortium (IMPC) provides a large, openly available resource for investigating gene function in systematically phenotyped knockout mice. Its web portal offers gene-centred access to measurements and phenotype calls, while programmatic access supports more specialised analyses but requires familiarity with the IMPC data model and application programming interfaces. We developed the IMPC Metabolic Data Explorer, an interactive Streamlit application that complements these access routes by making a versioned, locally available collection of numerical IMPC measurements accessible through linked filters, visualisations, candidate rankings and exports. The current resource comprises 206,927 mice and 498 numerical parameters from 12 phenotyping centres in IMPC Data Release 24, with a manually curated panel of 28 metabolism-related parameters providing a focused entry point. Users can explore original measurements, centre- and sex-standardised values, compare mutant mice with global or temporally matched controls, visualise individual weight trajectories, and prioritise candidate genes using descriptive rankings of early weight, late weight, weight gain and sex differences. All views are explicitly exploratory and retain group-size information to support informed interpretation. The application is available both as source code and as a Docker container, while the underlying AnnData resource will be released alongside the manuscript. The IMPC Metabolic Data Explorer bridges intuitive portal-based exploration with customizable programmatic analysis, enabling both rapid interrogation and in-depth analysis of metabolic phenotypes. By facilitating systematic investigation of energy metabolism and gene–phenotype relationships, the platform provides a versatile resource for metabolic research and broader functional genomics.

## 1 Introduction

Systematic mouse phenotyping is a key strategy for investigating mammalian gene function and its relationship to physiology and disease. The International Mouse Phenotyping Consortium (IMPC) has implemented this approach at scale, with the overarching goal of generating and phenotyping knockout mouse lines for every protein-coding gene in the mouse genome. This effort is coordinated across multiple international centres using standardised phenotyping pipelines that assess a broad range of physiological systems, enabling comprehensive and comparable characterisation of gene function [1, 2, 3]. Procedures and parameters are defined through the International Mouse Phenotyping Resource of Standardised Screens (IMPReSS) [4], while the resulting resource supports statistical analysis, phenotype discovery and the investigation of pleiotropy across physiological systems [5, 6, 7, 8].

The official IMPC web portal (https://www.mousephenotype.org) provides a dedicated page for each gene, presenting statistically derived phenotype calls, interactive charts of the underlying measurements, and options to download both summary and raw data. These interfaces are well suited to inspecting individual genes and their phenotypes. The consortium also provides programmatic access and bulk-download routes [9, 3]. These routes serve complementary needs: portal-based exploration is readily accessible but follows the structure and representations offered by the website, whereas custom analyses through the application programming interface (API) require programming skills and detailed knowledge of IMPC identifiers, procedures and metadata conventions. The API itself is flexible and powerful, but its query syntax and data structures can present a barrier to researchers whose primary expertise lies in experimental metabolism or functional genomics.

Genetic studies have revealed a strong heritable component to metabolic regulation and disease risk [10]. Translating these associations into biological understanding requires functional evidence on how individual genes influence energy balance, body weight, body composition, glucose homeostasis and other clinically relevant metabolic traits. To streamline exploratory queries on candidate metabolic genes, we developed an integrated, user-friendly interface to systematically phenotyped knockout mouse data from the IMPC. The interface brings together several complementary views of IMPC metabolic phenotyping data within a single exploratory workflow. It enables direct comparison of multiple genes, rapid navigation between cohort-level summaries and individual-level measurements, visualization of longitudinal body-weight trajectories, and stratification by phenotyping centre and sex. Together, these features reduce the need for custom data processing and broaden the scope of exploratory analyses available at the standard gene-centred portal. The value of systematic, dataset-wide investigation in this domain has previously been demonstrated by an IMPC analysis of 2,016 knockout strains, which revealed extensive genetic contributions to metabolic phenotypes and identified previously unrecognized metabolic genes. Notably, 44% of genes with strong metabolic phenotypes had not previously been linked to metabolism in mice, including 51 genes with no prior functional annotation, while human orthologues of 23 of these genes contained variants associated with metabolic disease phenotypes [11].

We developed a browser-based application for interactive exploration of numerical data from the IMPC early-onset phenotyping pipeline. The **IMPC Metabolic Data Explorer** provides a focused resource for metabolic research, enables access to the complete numerical dataset from a defined IMPC release, and connects dataset-wide candidate rankings with detailed gene- and animal-level data. It complements the official IMPC portal and its statistical phenotype calls by supporting exploratory analysis, hypothesis generation and export of selected data for further investigation.

## 2 Data Resource and Preprocessing

### 2.1 IMPC Data Release 24

The current application uses a fixed snapshot of the IMPC early-onset pipeline from Data Release 24 (DR24) [12]. The AnnData file was generated on 14 August 2026 and represents the version used in this manuscript. It contains 206,927 mice, 498 numerical phenotyping parameters and data from 12 IMPC centres. Table 1 provides a detailed overview of the dataset.

**Table 1:** Composition of the IMPC Data Release 24 early-onset AnnData resource used by the IMPC Metabolic Data Explorer. Counts describe the fixed file generated on 14 August 2026.

| Dataset characteristic | Count |
|---|---|
| Mice / AnnData observations | 206,927 |
| Unique mouse identifiers | 206,927 |
| Numerical parameters / AnnData variables | 498 |
| IMPC phenotyping centres | 12 |
| Distinct gene symbols | 9,179 |
| Genes represented at more than one centre | 201 |
| Control mice | 48,753 |
| Experimental mice | 158,174 |
| Female mice | 103,221 |
| Male mice | 103,706 |
| Expert-curated metabolic parameters | 28 |
| Parameters marked as body-weight related | 16 |
| Directly reported parameters | 495 |
| Derived parameters | 3 |
| Floating-point parameters | 324 |
| Integer parameters | 174 |

The 12 centres are WTSI (Wellcome Trust Sanger Institute, Hinxton, UK), JAX (The Jackson Laboratory, Bar Harbor, ME, USA), MRC Harwell (Mary Lyon Centre, MRC Harwell Institute, Harwell, UK), UC Davis (Mouse Biology Program, University of California, Davis, CA, USA), HMGU (German Mouse Clinic, Helmholtz Zentrum München, Neuherberg, Germany), CCP-IMG (Czech Centre for Phenogenomics, BIOCEV – Institute of Molecular Genetics, Vestec, Czech Republic), TCP (Toronto Centre for Phenogenomics, Toronto, Canada), BCM (Baylor College of Medicine, Houston, TX, USA), ICS (Institut Clinique de la Souris, Illkirch, France), RBRC (RIKEN BioResource Research Center, Tsukuba, Japan), KMPC (Korea Mouse Phenotyping Center, Seoul, South Korea), and MARC (Model Animal Research Center, Nanjing University, Nanjing, China).

The near-equal numbers of female and male mice support sex-stratified exploration, while the 201 genes represented at more than one centre provide a defined subset for cross-centre inspection.

All 498 parameters are numerical and are classified as integer or floating-point values. Of these, 495 are directly reported parameters and three are derived weight parameters. The data cover 23 selectable procedure groups. A panel of 28 metabolism-related parameters was manually curated by domain experts to provide the default view, while all 498 parameters remain available through a custom selection mode.

The resource was assembled with a separate application provisionally named **IMPC Downloader** (manuscript in preparation). Briefly, the workflow retrieves early-onset data exposed by the IMPC API, performs quality control and preprocessing, and stores the resulting matrices and metadata in a single AnnData file. The intended data definition includes all DR24 records returned for the IMPC early-onset pipeline, excluding serial measurements. Records were filtered for `age_at_measurement` between 6 and 16; historical mice born before 15 November 2010 were excluded.

### 2.2 AnnData Representation

Each observation (obs) in the AnnData object represents one mouse. Observation metadata comprise the phenotyping centre, external sample and mouse identifiers, strain, date of birth, sex, cohort type, gene symbol and zygosity. Each variable (var) represents one numerical IMPC parameter and includes its description, working name, pipeline identifier, parameter and value type, unit, expected phenotyping week, and the number of centres and mice contributing measurements.

The primary matrix stores original measurements. Additional matrices of identical dimensions store conventional Z-scores, robust Z-scores, and the animal’s age and body weight associated with each measurement. Conventional Z-scores are calculated within centre-by-sex strata as the value minus the group mean divided by the group standard deviation. The groupwise scaling makes alternative, centre- and sex-adjusted representations directly available without discarding the original measurements.

Robustly scaled values were calculated within the same centre-by-sex strata using the `RobustScaler` implementation from scikit-learn. For each parameter, the stratum-specific median was subtracted from each measurement and the result was divided by the interquartile range (IQR; 75th percentile minus 25th percentile). Compared with conventional Z-score scaling, this transformation is less sensitive to extreme observations because its location and scale estimates are based on the median and IQR rather than the mean and standard deviation.

The three derived weight parameters summarise longitudinal weight information: `min_6-8` is the minimum available body weight during weeks 6–8, and `max_14-16` is the maximum available body weight during weeks 14–16. A derived value is missing only when no source measurement is available within its respective window. `weight_gain` is defined as `max_14-16 – min_6-8`.

## 3 Implementation and Deployment

The IMPC Metabolic Data Explorer is implemented in Python 3.11 using Streamlit [13] for the interactive interface and Plotly [14] for browser-based visualisation. AnnData provides the central data model [15], with pandas, NumPy and SciPy supporting tabular, numerical and sparse-matrix operations. OmegaConf is used for central configuration.

The application separates interface code from reusable business logic. A single Streamlit entry point defines the page structure and session state, while dedicated modules implement configuration validation, loading and caching, filtering, control assignment, descriptive statistics, plotting, longitudinal weight processing and export. Paths, cohort labels, matrix layers, ranking parameters, colour mappings, symbols, pagination and display thresholds are held in a central YAML configuration. Internal validation detects inconsistent layer names, control methods and display settings before the application is used.

The 5-GB AnnData object is loaded once and cached in memory for the lifetime of the application process. Internal deployment currently uses 32 GB RAM. Initial loading takes a few seconds in the tested environment; subsequent interactions are generally immediate or complete within a few seconds when large control cohorts are plotted. These observations are descriptive rather than a formal benchmark.

The reference deployment uses Docker and mounts the data file at runtime instead of embedding it in the image. This separates the application from the versioned data resource and allows the AnnData file to be replaced when a new IMPC release becomes available. The application has been used internally on macOS and Linux. It is not intended to be maintained as a centrally hosted public service; the source code will be publicly available on GitHub, allowing users to run the explorer in their own environment, either from the source code or via a Docker container.

## 4 The Streamlit App For Interactive Data Exploration

### 4.1 The Sidebar - Cohort and Parameter Selection

The sidebar organises exploration into four consecutive choices: mice, parameters, data representation and control-assignment strategy. Mice can be filtered by gene, phenotyping centre, sex, cohort type and zygosity. Filter options cascade: an upstream selection restricts the valid options shown by downstream fields, and selections that become invalid are removed from the session state. Empty fields retain all values.

Parameter selection begins either with the metabolism-focused phenotype panel or in custom mode. The latter allows users to select one or more procedure groups and then individual parameters, while also providing direct access to the complete set. Parameters are labelled with both their stable identifiers and working names to avoid ambiguity. Selections persist when users move between the metabolic and custom modes.

Users can display original values, conventional Z-scores, robust Z-scores, or the age or body weight associated with each measurement. The latter two views use contextual values stored for every measurement, allowing users to inspect when, and at what body weight, a procedure was performed. The initial application view is shown in Figure 1.

**Figure 1:**
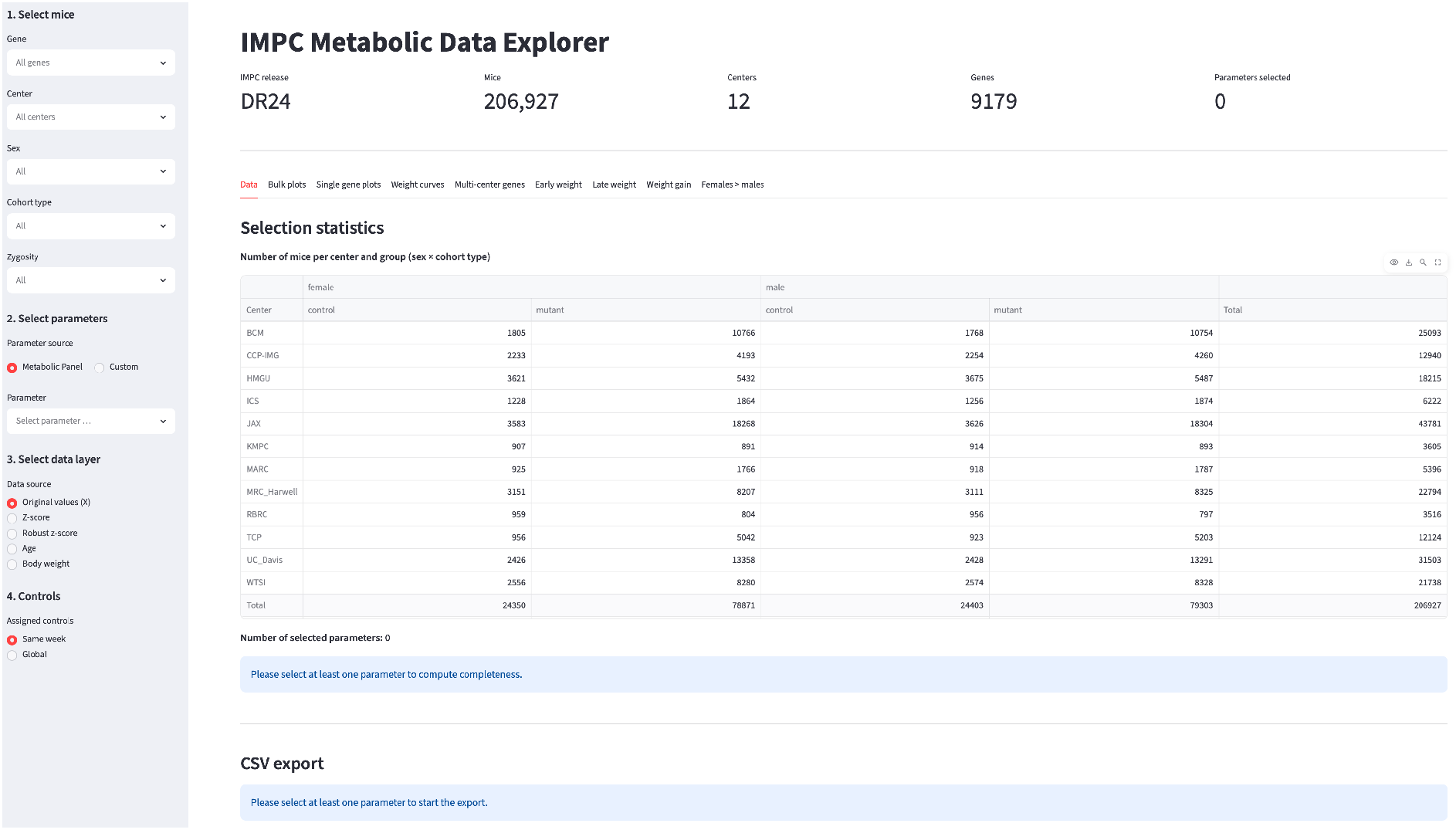
Start view of the IMPC Metabolic Data Explorer after loading Data Release 24. The left sidebar provides the primary mouse and parameter filters, while the main panel summarises the loaded resource and provides access to the data, visualisation and ranking views.

### 4.2 The Data Tab - Selection Summary and Export

The application reports the IMPC release and the numbers of selected mice, centres, genes and parameters. The Data view summarises the current subset as a centre-by-sex-by-cohort count table and reports the fraction of non-missing cells across the selected mouse-parameter matrix. These summaries make sparse or unbalanced selections visible before plots are interpreted or data are exported.

For any selected parameter set and data representation, the application combines mouse demographic data and measurements in a flat table. A preview is shown before download, and parameter columns retain both stable identifiers and working names. The resulting UTF-8 CSV file can be used for subsequent statistical analysis in standard data-science environments.

### 4.3 The Bulk plots Tab - Population-level Views

Bulk plots provide a cross-center context for one parameter at a time. Histograms show the filtered value distributions in separate facets for each centre, divided into female and male control and mutant groups. Time plots display individual observations by exact measurement date, again separated by centre. The date is calculated from the API-provided date of birth and exact age in days at measurement. The app-wide use of plotly allows user interaction, e.g. track hiding, zooming, export. Interactive tooltips retain mouse, cohort, zygosity, gene and date information.

The bulk views deliberately ignore the sidebar’s gene selection while retaining the other cohort filters. Their purpose is to show the wider distribution against which a selected gene can be interpreted, rather than silently reducing the contextual population to that gene.

Figure 2 illustrates the complementary distributional and temporal views for parameter `IPG_011_001 - initial_response_to_glucose_challenge` from the IpGTT (intraperitoneal glucose tolerance test) procedure.

**Figure 2:**
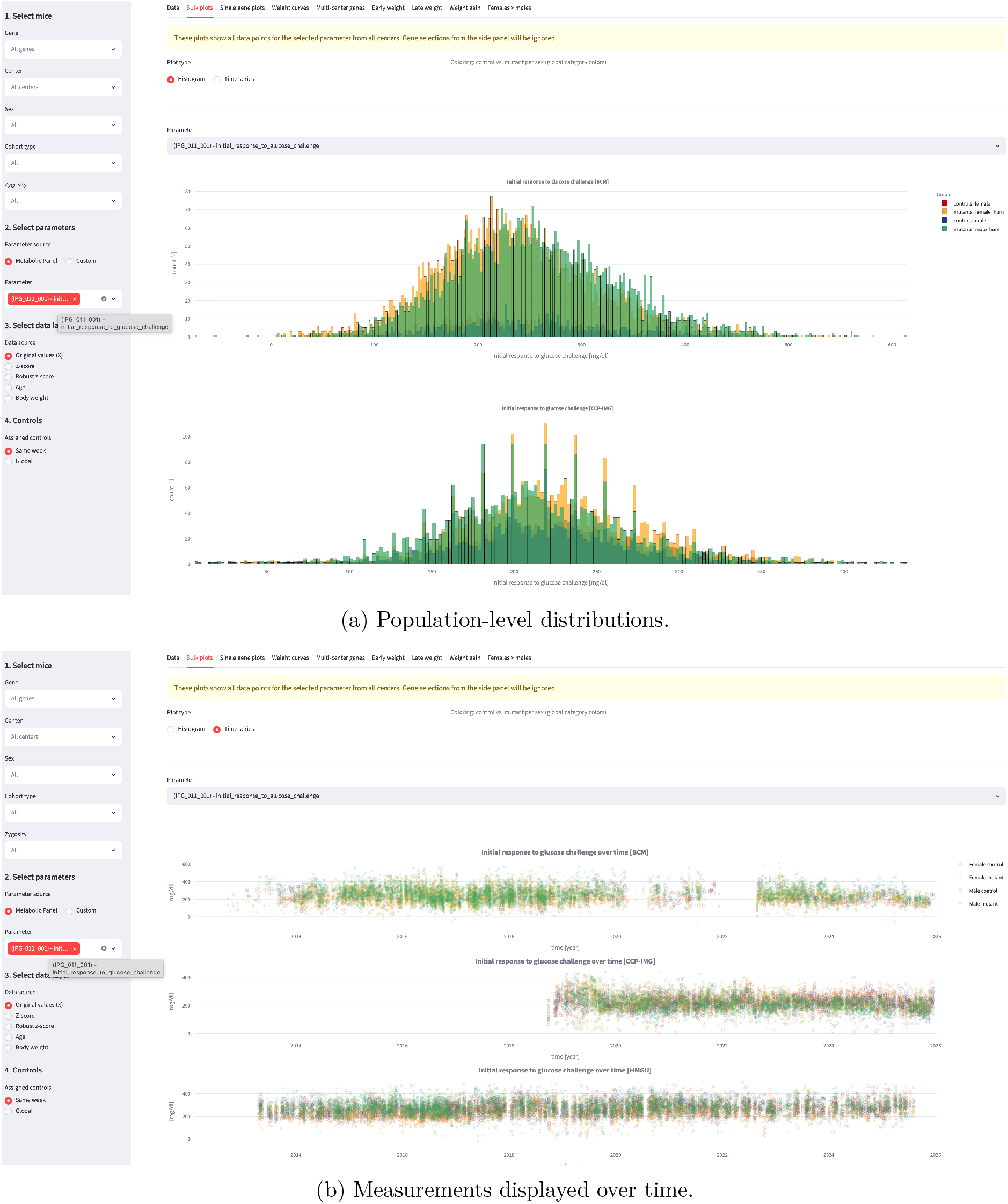
Population-level exploration of the intraperitoneal glucose tolerance test parameter IPG_011_001 (initial response to glucose challenge). (A) Histograms show the parameter distributions across the selected population and experimental groups. (B) The complementary time view displays individual measurements by date, providing temporal context for the observed distributions.

### 4.4 The Single-gene plots Tab - Single-gene Views and Control Assignment

Single-gene views support detailed inspection of one gene-centre combination. Boxplots place female controls, female mutants, male controls and male mutants side by side for every selected parameter. Mutant observations are overlaid as individual points, with distinct marker symbols for homozygous, heterozygous and hemizygous mice. Group sizes are displayed directly.

Two alternative control definitions are available in the sidebar. The **Global** option uses all control mice of the same centre and sex. It is intended as a broad exploratory reference and may be inappropriate for parameters with substantial temporal variation. The **Same week** option uses control mice of the same centre and sex measured in ISO calendar weeks represented among the selected gene’s mutant mice. Users can inspect time plots to decide whether temporal matching is important for a given parameter.

Single-gene time plots complement the boxplots by displaying all centre- and sex-matched controls as background, the same-week controls as a highlighted reference set, and the selected mutants as individual points. This view makes temporal coverage and possible drift visible without implying a formal statistical comparison.

The linked boxplot and time-plot views are illustrated for one gene-centre combination in Figure 3.

**Figure 3:**
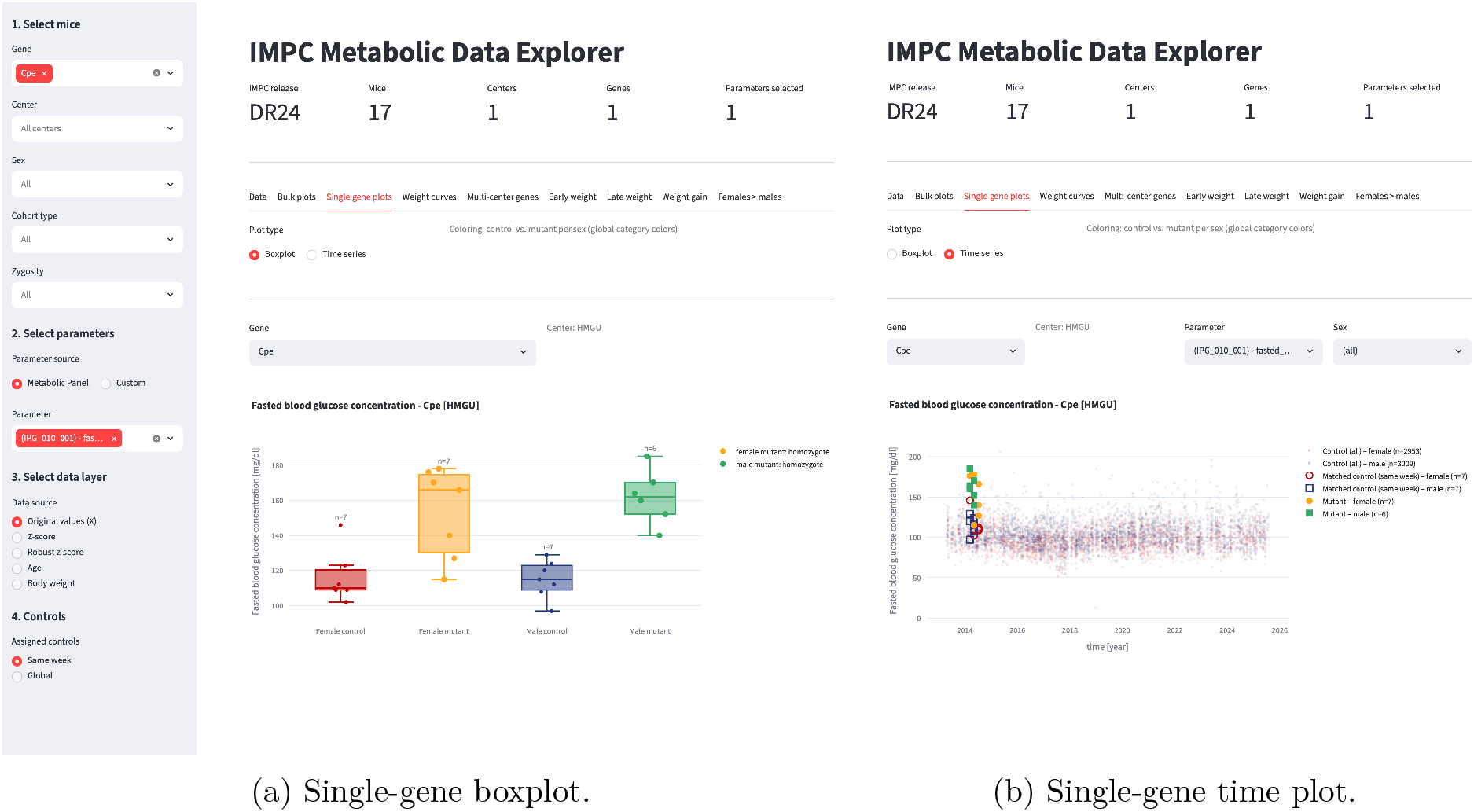
Gene-centred exploration of *Cpe* measured at HMGU for the intraperitoneal glucose tolerance test parameter IPG_011_001 (initial response to glucose challenge). (**A**) The boxplot compares control and mutant groups while retaining individual mutant observations and zygosity information. (**B**) The corresponding time plot places the measurements in temporal context and distinguishes the assigned controls. The example demonstrates application functionality and is not intended to establish a genotype–phenotype association.

### 4.5 The Comparison Tab - Multivariate Parameter Exploration

The Comparison tab provides a paired and multivariate view of selected measurements. It becomes available when at least one gene and two parameters have been selected in the sidebar. The user then chooses one of the two visualisation modes, selects a gene and, where required, a phenotyping centre, and retains the cohort, sex, zygosity and control-assignment filters defined in the sidebar.

The **Scatter plot** mode compares two distinct parameters for the same mice. Either original values, conventional Z-scores or robust Z-scores can be displayed, and a swap control exchanges the parameter assigned to the two axes. Individual observations are encoded using the application’s standard sex and cohort-type scheme: marker shape distinguishes females and males, while marker fill distinguishes controls and mutants. Plotly hover information exposes the corresponding mouse and measurement metadata. Compact marginal boxplots are shown for the two selected parameters. The scatterplot itself is restricted to mice with both measurements, whereas each marginal boxplot uses all available observations for its respective parameter; the two displays can therefore represent different sample sets. This distinction is stated directly in the interface so that marginal distributions are not mistaken for summaries of the paired scatterplot sample.

Figure 4 shows the paired scatterplot together with its marginal parameter distributions.

**Figure 4:**
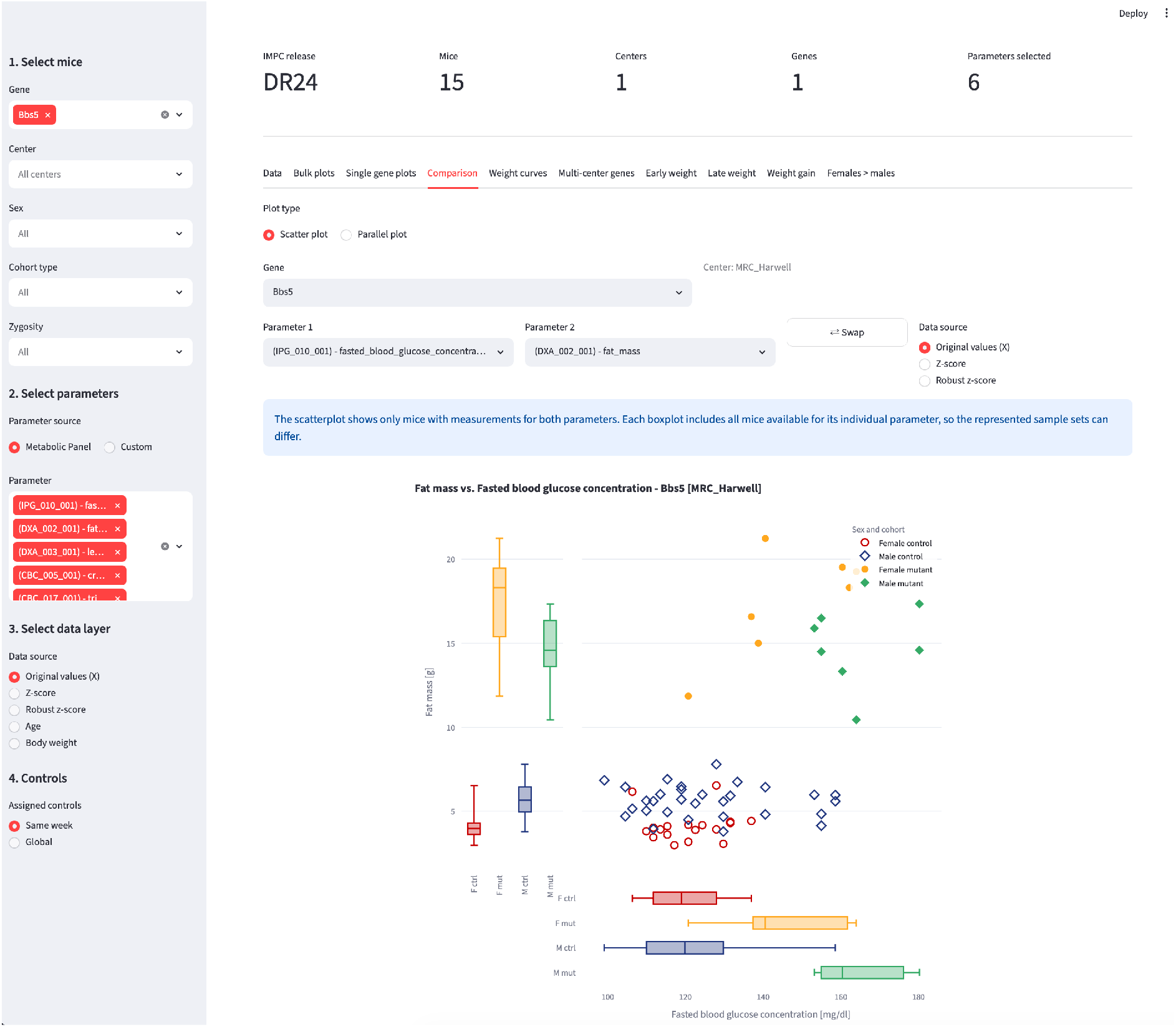
Pairwise comparison of two selected parameters in the Comparison tab. The scatter plot shows paired observations for the selected gene and centre, while the marginal boxplots summarise all available observations for the respective parameters. Marker shape and fill distinguish sex and cohort type, respectively.

The **Parallel plot** mode uses all parameters selected in the sidebar. It is restricted to conventional or robust Z-scores, because the parameters may otherwise be expressed in incompatible physical units. After selecting a gene and, where applicable, a centre, the app retains mice with complete observations across all selected parameters and draws one trajectory per mouse. Line colour identifies the sex-by-cohort group, and the interactive Plotly legend allows the four groups to be shown or hidden independently. The number of complete trajectories is reported alongside the plot, making the reduction in sample size transparent when parameters have different missingness patterns.

Figure 5 illustrates the corresponding multivariate view. Both modes are intended for interactive data exploration and quality assessment; they do not perform inferential testing or establish genotype–phenotype associations.

**Figure 5:**
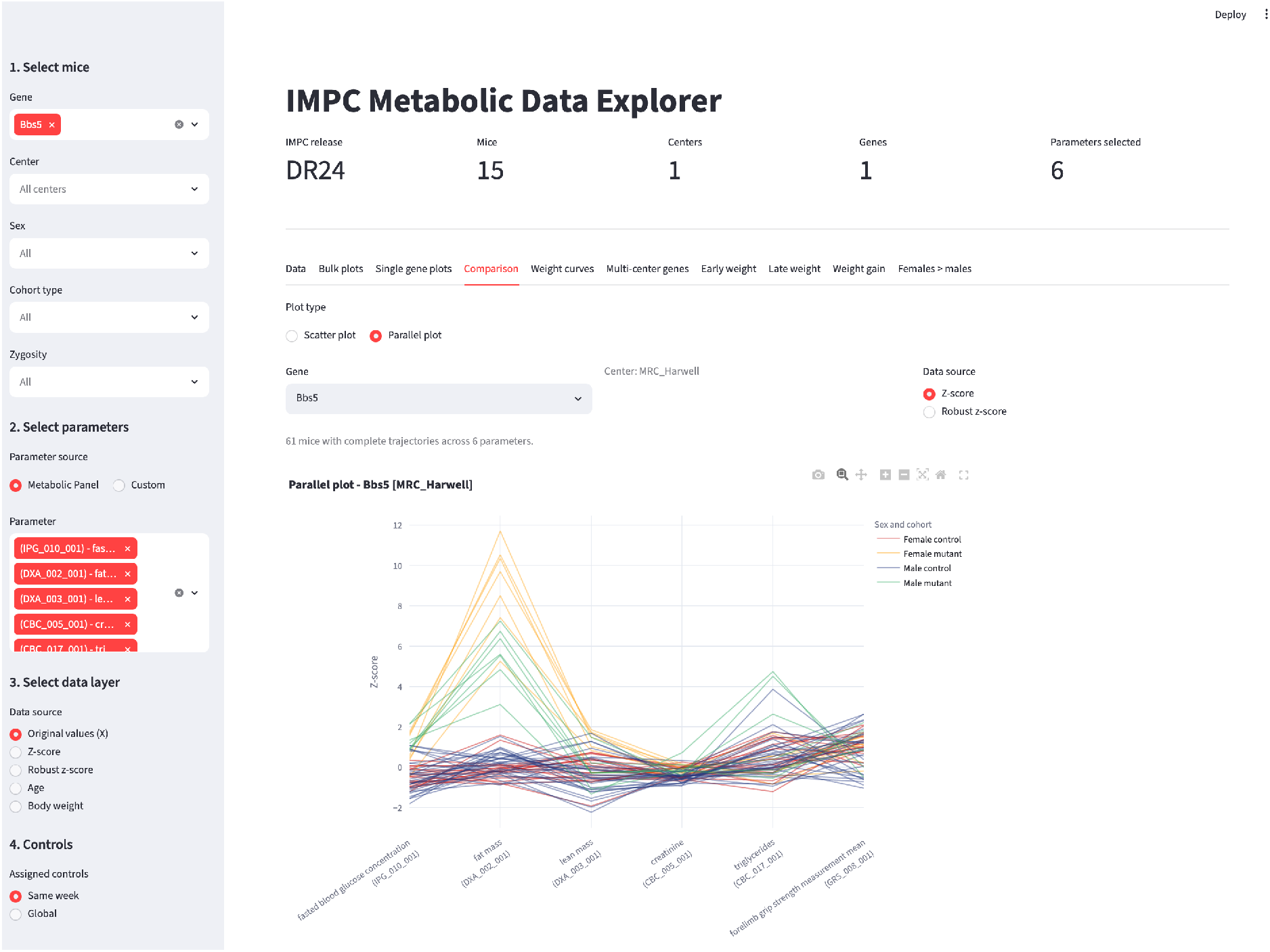
Multivariate exploration with the Parallel plot in the Comparison tab. Each line represents one mouse with complete observations across the selected parameters after standardisation. Line colours identify sex and cohort type; the interactive legend permits individual groups to be shown or hidden.

### 4.6 The Weight curves Tab - Longitudinal Body-weight Trajectories

The Weight curves view reconstructs individual body-weight trajectories for a selected gene-centre combination. Age and body weight associated with each measurement are collected, assigned to integer age weeks and aggregated to a single value per mouse and week. If more than one weight is available within a week, the maximum is retained. This rule prevents transiently reduced body-weight measurements obtained after the fasting period preceding the intraperitoneal glucose tolerance test (IpGT) from being used as representative points on a physiological weight trajectory.

Body-weight trajectories for mutant and control animals can be displayed as individual lines. For knockout lines phenotyped in both homozygous and heterozygous animals, trajectories from both groups are displayed within the same plot, with each group clearly identified in the legend. The interactive visualization allows users to selectively display or hide specific zygosity groups and sexes, facilitating comparisons of body-weight trajectories across genotypes and between males and females. A complementary view shows individual mutant trajectories against sex-specific control bands spanning the 10th–90th and 25th–75th percentiles. Controls are represented by open, semi-transparent symbols, whereas mutants use filled symbols; sex is additionally encoded by marker shape. A dedicated export provides one row per mouse and one column per occupied age week.

For weight curves, the **Same week** option assigns complete control trajectories based on the birth weeks represented among mutant animals, rather than parameter-specific measurement weeks. This birth-cohort matching is intentional because body weights are collected at varying ages and must first be binned to obtain readable longitudinal trajectories. The selection of the *Global* option for controls is not available for weight curves.

Figure 6 shows the two complementary displays of individual trajectories and control percentile bands.

**Figure 6:**
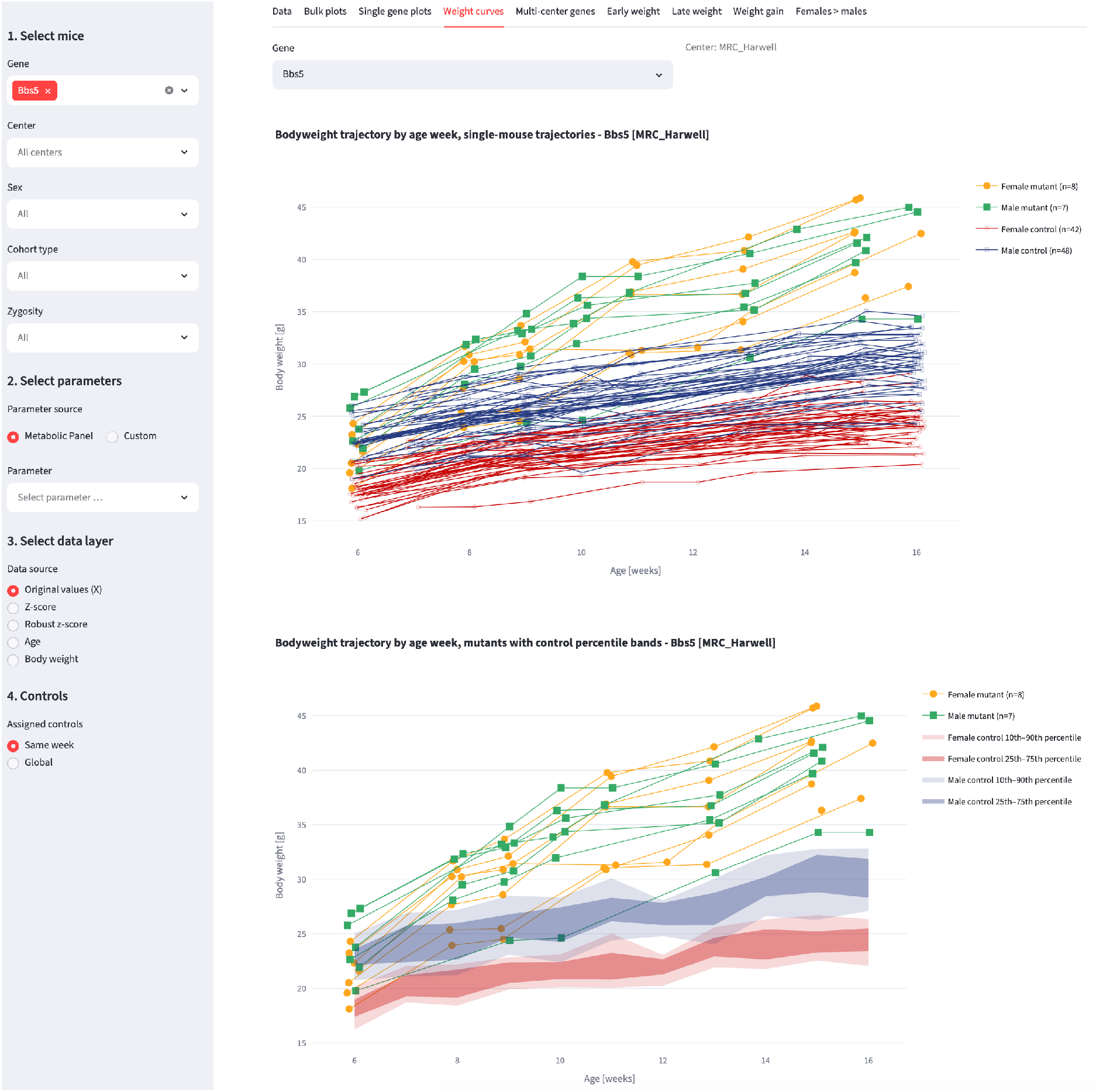
Longitudinal body weight exploration for *Bbs5* at MRC Harwell. The upper view displays individual trajectories of mutant mice and their assigned controls. In the lower view, individual mutant trajectories are shown against control percentile bands spanning the 25th–75th and 10th–90th percentiles, enabling inspection of trajectories relative to the control distribution.

### 4.7 The Multi-center genes Tab - Genes Measured across Centres

A dedicated table lists genes phenotyped at more than one centre, allowing users to identify genes with data available across different experimental settings. Users can select one or multiple genes from the table and transfer them directly to the gene filter. Once the genes have been selected, users can navigate to the Data section and select one or more phenotyping centres to explore and compare the corresponding measurements. Importantly, data availability may vary across centres, as not all phenotyping parameters are mandatory or consistently measured at every centre. Similarly, sex-specific data may be incomplete, with measurements available only for males or females in some cases. Consequently, the absence of certain parameters or sex-specific measurements reflects differences in data collection and availability rather than a limitation of the application. This functionality facilitates the exploration of centre-specific data coverage and the identification of genes measured across multiple experimental settings. However, it serves as a navigation and data exploration tool and does not perform statistical adjustment for centre effects or meta-analysis. The table is shown in Figure 7.

**Figure 7:**
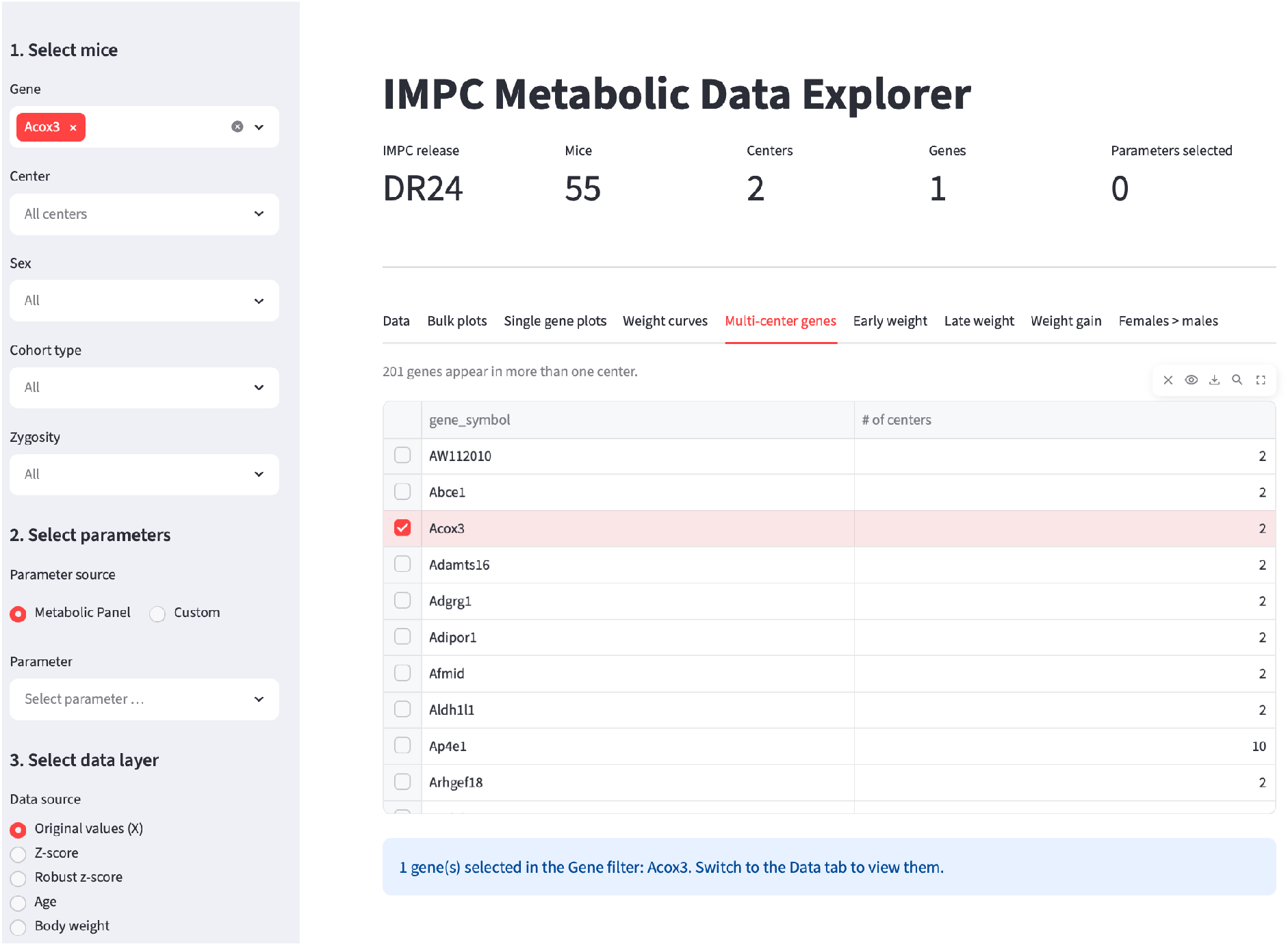
Navigation through genes represented at more than one phenotyping centre. The table lists multi-centre genes and allows one or more entries to be transferred to the sidebar gene selection. Users can subsequently inspect the selected genes in the ‘Single-gene plots’ view, choose parameters and compare their centre-specific data.

### 4.8 Weight-associated Ranking Tabs

Four tabs provide weight-associated ranking tables that support hypothesis generation for weight-related phenotypes:

**Early weight** ranks gene-centre-sex groups by the median minimum weight during weeks 6–8. **Late weight** ranks the same group definition by the median maximum weight during weeks 14–16. **Weight gain** ranks groups by the median difference between late and early weight. **Females > males** ranks gene-centre groups by the difference between female and male median late weight.

Users can inspect the highest or lowest values and can choose between original, conventionally standardised and robustly standardised representations. Rankings are calculated across all mutant mice and are deliberately independent of the current sidebar filters. Mutant zygosities are combined at this stage. Each row displays the contributing number of mice, allowing users to judge small groups directly. No minimum group size or inferential threshold is imposed because the rankings are intended solely to identify candidates for further inspection, not to establish phenotype associations.

Selecting a ranking row transfers its gene, centre and, where applicable, sex to the sidebar. Users can then move directly to single-gene plots or weight curves, examine zygosity and individual measurements, compare alternative control sets and export the relevant data. This connection between overview and detail is a central design feature of the application.

The four independent ranking views are summarised in Figure 8. Their underlying early-weight, late-weight and weight-gain variables are defined in Section 2.2.

**Figure 8:**
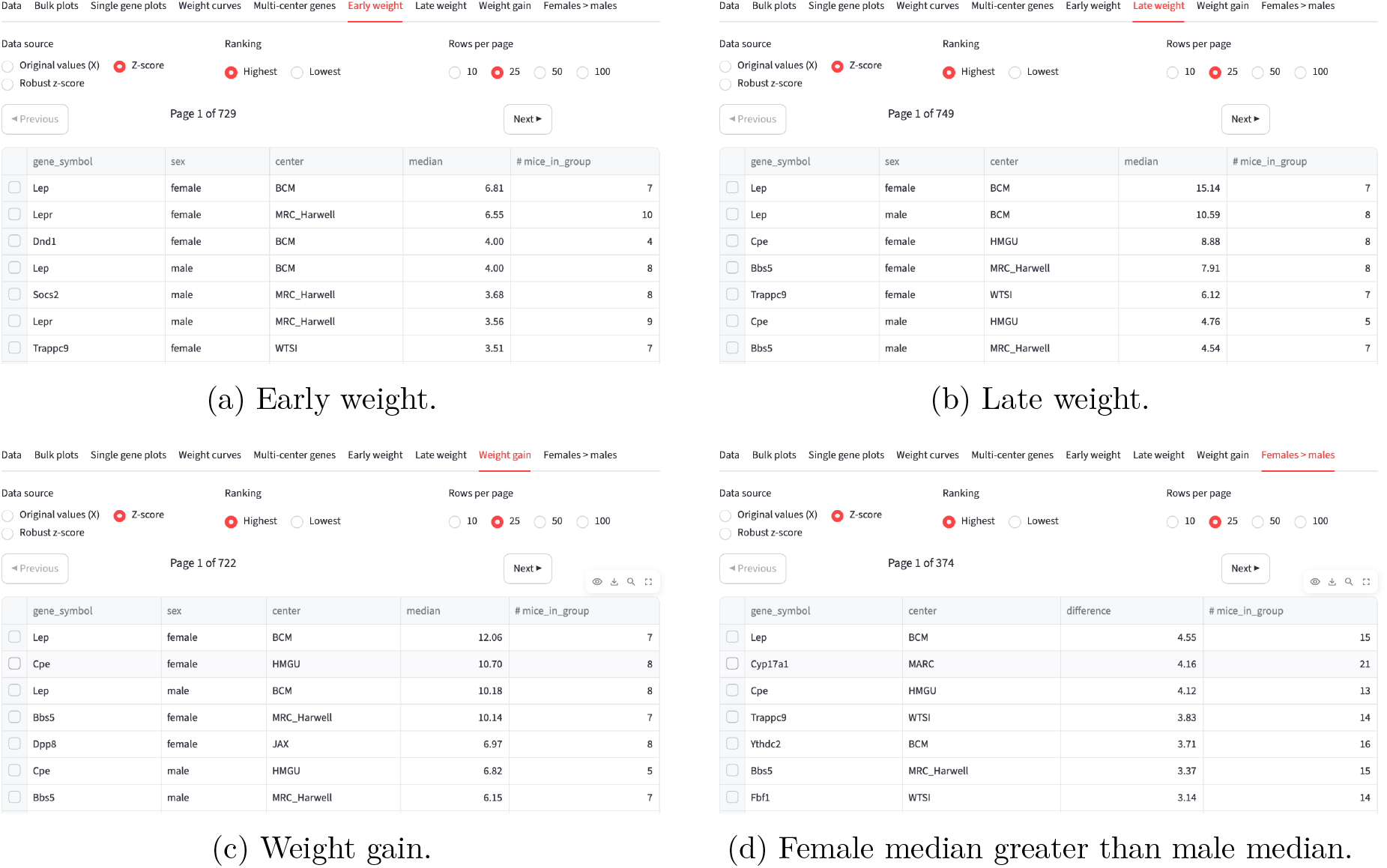
Dataset-wide rankings of weight-related phenotypes. The derived early-weight, late-weight and weight-gain variables are defined in Section 2.2. (a–c) Mutant gene–centre–sex groups are ranked independently by their median early weight, late weight or weight gain. (d) Gene–centre groups are ranked by the difference between female and male median late weight, showing groups in which the female median is higher. Selecting a row transfers its gene, centre and, where applicable, sex to the sidebar for subsequent inspection in the Single gene plots or Weight curves view. Rankings support exploration rather than inferential testing.

## 5 Application Examples and Results

### 5.1 Typical Workflows

The application supports three common exploratory workflows. First, a researcher can obtain a rapid overview of a candidate gene by selecting it together with metabolic or custom parameters, reviewing the available centres and cohorts, and moving between boxplots, time plots and export. Second, multiple genes can be selected and compared against a common population context, with scaled representations helping to reveal differences that may be obscured by parameter-specific units or centre- and sex-dependent distributions. Third, users can begin with a weight-related ranking to identify top genes associated with higher body weight or an obesity-prone phenotype, as well as genes associated with lower body weight relative to controls, and then follow specific gene–centre–sex groups into individual body-weight trajectories and raw measurements.

To illustrate the phenotype-driven exploration workflow, we selected *Bbs5* (Bardet–Biedl syndrome 5) as a representative case study (Figure 9). *Bbs5* encodes a component of the BBSome protein complex, which regulates protein trafficking and signalling in primary cilia. Pathogenic variants in human *BBS5* are associated with Bardet–Biedl syndrome (BBS), a rare inherited ciliopathy characterized by multiple clinical manifestations, including early-onset obesity, retinal degeneration, renal abnormalities and metabolic dysfunction. Obesity is a prominent feature of BBS and has been linked to disrupted hypothalamic regulation of energy balance, hyperphagia and altered leptin signalling [16, 17]. Experimental studies using BBS5-deficient mice have further reported increased body weight and adiposity, hyperphagia, impaired glucose tolerance, insulin resistance and alterations in metabolic hormone signalling, supporting a role for BBS5 in the regulation of energy homeostasis [18, 19]. These established associations make *Bbs5* a biologically relevant example for demonstrating how the Metabolism Explorer Tool can identify and characterize obesity-associated metabolic phenotypes.

**Figure 9:**
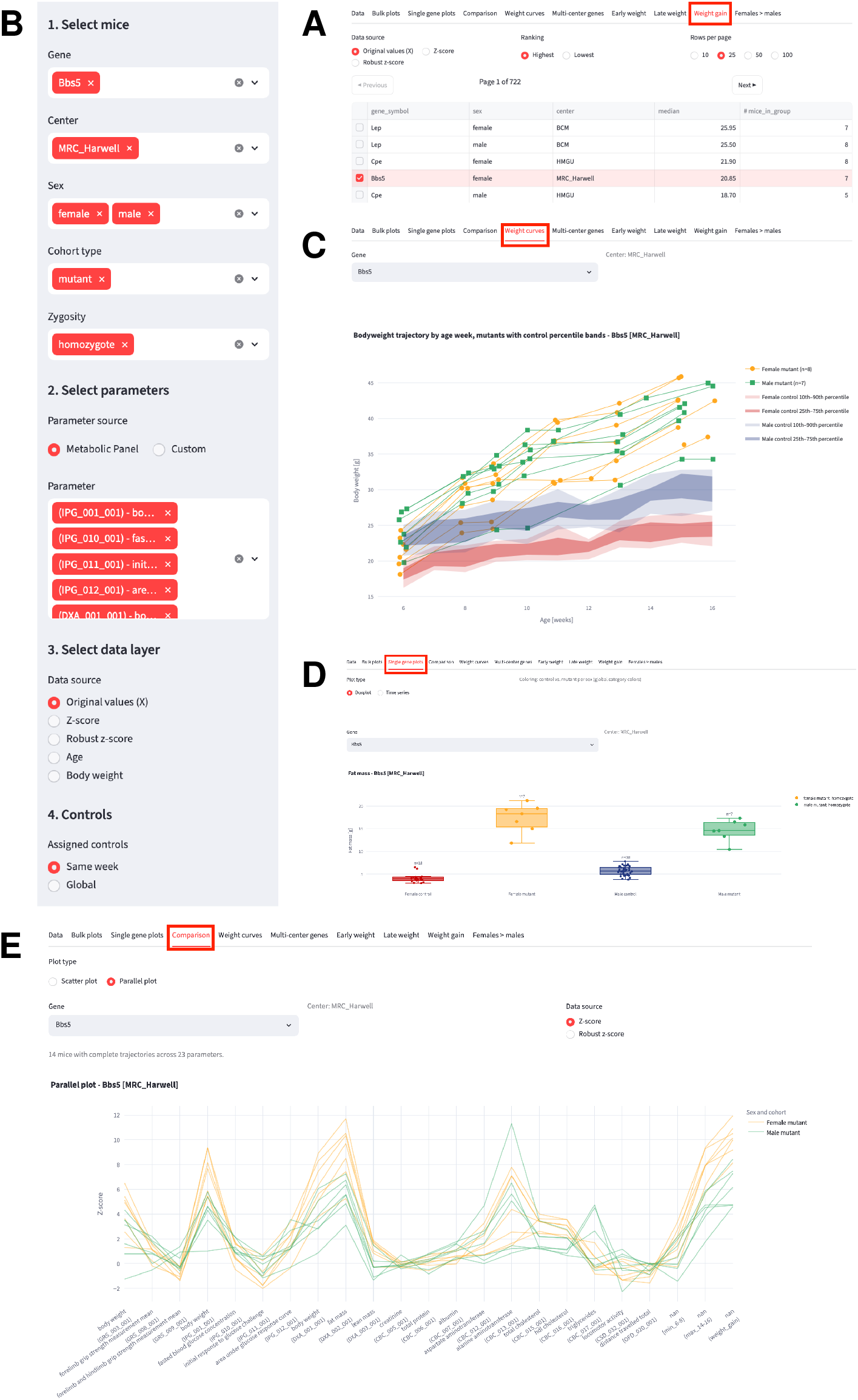
Exemplary workflow of case study *Bbs5*. **A** The ‘Weight gain’ tab lists *Bbs5* as one of the top genes with respect to weight gain. The gene is selected using the checkbox, resulting in gene and center selection in the sidebar (**B**). Changing to the ‘Weight curves’ tab directly provides the individual body weight trajectories for the *Bbs5* mutants, along with aggregated control data, shown als ribbons (**C**). Effects of the *Bbs5* knockout on any parameter selected in the sidebar can be viewed in the ‘Single-gene plots’ tab (**D**). A parallel plot in the Comparison plot allows inspection of multiple-parameter Z-score trajectories (**E**).

Starting from the ‘Weight gain’ view, users can rank gene–centre–sex groups according to body-weight measurements and identify genes associated with increased or decreased body weight relative to the reference population. In this example, *Bbs5* mutant cohorts were selected for further investigation (Figure 9). The interactive sidebar then allows users to refine the analysis by selecting the phenotyping centre (when data from multiple centres are available), sex, cohort type and zygosity, as well as the metabolic parameters of interest. The ‘Weight curves’ view displays individual longitudinal body-weight trajectories alongside sex-matched control percentile bands, enabling users to examine the onset and progression of the phenotype and the degree of inter-individual variability. Consistent with the established obesity phenotype associated with BBS, *Bbs5* mutant mice of both sexes showed markedly elevated body-weight trajectories relative to the reference controls. The ‘Single-gene plots’ view can subsequently be used to interrogate individual metabolic measurements underlying this phenotype. In the example shown, examination of fat mass revealed increased adiposity in *Bbs5* mutants compared with controls. Finally, the ‘Comparison’ view integrates the selected metabolic parameters as standardized Z-scores in a parallel-coordinate plot, allowing users to examine coordinated phenotypic changes across individual animals and to identify the parameters showing the largest deviations from the reference controls. Together, the *Bbs5* case study demonstrates how the Metabolism Explorer Tool supports a continuous workflow from phenotype-based gene prioritization through cohort refinement and longitudinal assessment to individual-level and multivariate metabolic characterization, thereby facilitating investigation of obesity-associated genes and their broader metabolic consequences.

## 6 Discussion

The IMPC Metabolic Data Explorer complements existing IMPC access routes by combining a compact, versioned local dataset with interactive cohort selection, alternative data representations, longitudinal views, candidate rankings and export. Its metabolic panel provides a focused entry point for energy-metabolism researchers, while the custom mode extends the same interface to every numerical parameter contained in the DR24 early-onset resource. The linked ranking-to-detail workflow reduces the technical steps required to move from broad candidate prioritisation to inspection of individual animals and suitable controls.

The application is intentionally descriptive. It does not reproduce the IMPC’s formal statistical pipeline or phenotype calls, and it does not estimate adjusted genotype effects, perform hypothesis tests or correct for multiple comparisons. Ranked groups can be small, and the absence of a minimum sample-size threshold places responsibility on users to examine the displayed group counts and underlying observations. Zygosities are combined in the rankings, but can be separated during subsequent inspection. Similarly, centre-specific groups are retained rather than pooled, avoiding an unqualified cross-centre mixture but not modelling centre effects.

The control options also require informed use. Global controls provide a broad centre- and sex-specific reference, whereas same-week controls are preferable when measurements vary over calendar time. Weight curves use birth-cohort matching and weekly age bins for a different purpose: to obtain readable longitudinal comparisons from weights collected at non-uniform time points. These definitions are exposed in the interface and should be understood as exploratory choices rather than substitutes for a study-specific statistical design.

The application has so far been used internally and has received positive informal feedback, but no structured external usability study has been performed. Correct display and extraction were checked during development through spot comparisons with the official IMPC portal. Future work may add automated regression tests, refine accessibility of the remaining colour-dependent plots, and incorporate feedback from external users. New AnnData snapshots can be generated when the IMPC releases updated data, allowing the interface to retain a versioned rather than live-query model.

By making numerical early-onset IMPC data accessible through a coherent exploratory workflow, the IMPC Metabolic Data Explorer lowers the practical barrier between gene-centred portal inspection and bespoke API-based analysis. It is intended to accelerate informed hypothesis generation while preserving a clear route back to individual measurements, group sizes and exportable data. In doing so, the tool expands the utility of the IMPC database for metabolic research, enabling systematic exploration of gene–metabolism relationships and facilitating the identification and prioritization of candidate genes and pathways for further investigation as potential therapeutic targets for obesity and other metabolic diseases.

## 7 Availability

The application source code is available at https://github.com/ExperimentalGenetics/IMPC_Explorer. IMPC source data are publicly available under the Creative Commons Attribution 4.0 International licence (CC BY 4.0) [20]. The processed AnnData file used for this manuscript is available on the Helmholtz Munich Repository via https://doi.org/10.82296/hmgu-nefeli.b5cz3-9vs76.

## ACKNOWLEDGEMENTS

We thank the International Mouse Phenotyping Consortium for making the data resource publicly available.

## DECLARATIONS

### CRediT Authorship Contribution Statement

Conceptualization (HM, MHA, ES); Data curation (HM, ES); Formal analysis (ND, HM, ES); Funding acquisition (MHA); Investigation (HM, ND, ES); Methodology (HM); Project administration (HM, MHA, ES); Resources (MHA, ES); Software (HM); Supervision (HM, ES); Validation (ND, ES); Visualization (HM); Writing – original draft (HM, ND); Writing – review & editing (HM, ND, MHA, ES).

### Declaration of Generative AI Use

The authors used AI-assisted coding agents (OpenAI Codex and Anthropic Claude Code) in a human-in-the-loop workflow to support Python code generation during development of the analysis pipeline. Large language models (ChatGPT and Claude) were used for language editing of the manuscript. Multiple model versions were employed over the course of the project. AI tools were not used to generate the underlying data, perform data analysis autonomously, or make scientific interpretations or conclusions. All AI-generated code was manually reviewed, tested and validated by the authors. All AI-assisted text edits were critically assessed and revised. The authors retain full responsibility for the integrity and accuracy of the work.

### Animal Ethics

No animal experiments were performed as part of this study. This work analysed phenotyping and metadata resources generated and publicly released by the International Mouse Phenotyping Consortium.

